# Molecular Surveillance of Peridomestic Argasid Ticks Reveals *Borrelia puertoricensis* Infected *Alectorobius kelleyi* Bat Ticks in Nebraska, USA

**DOI:** 10.64898/2026.12.20.775633

**Authors:** Alexander R Kneubehl, Maria Shellman, Xia Lee, Jody Green, Maria Elena Bottazzi, Peter J. Hotez, Job E. Lopez

**Affiliations:** Baylor College of Medicine, Houston, Texas, USA; National School of Tropical Medicine, Baylor College of Medicine, Houston, TX, USA; Texas Children’s Hospital William T. Schearer Center for Human Immunobiology, Houston, Texas, USA; University of Nebraska Medical Center, Leon S. McGoogan Health Sciences Library, Omaha, Nebraska, USA; Wisconsin Department of Health Services, Madison, Wisconsin, USA; Nebraska Extension in Douglas-Sarpy Counties, Omaha, Nebraska, USA; Texas Children’s Hospital Center for Vaccine Development, Houston, TX, USA

## Abstract

We investigated argasid ticks collected from human dwellings in Nebraska, Pennsylvania, and Wisconsin from 2021-2026. Morphologic and molecular analyses identified all specimens as the bat tick, *Alectorobius kelleyi*. Pathogen screening detected the *A. kelleyi* rickettsial endosymbiont and *Borrelia puertoricensis*. A metagenomic analysis identified *B. puertoricensis* that was more closely related to a human-derived isolate from Wisconsin than to isolates from Mexico and Panama. Vertebrate 12S rDNA sequencing identified big brown bat (*Eptesicus fuscus*), house mouse (*Mus musculus*), and dog (*Canis lupus familiaris*) DNA in *B. puertoricensis*-positive ticks. These findings provide further evidence of an enzootic cycle involving a distinct *B. puertoricensis* genotype in the United States, complementing previous reports of *B. puertoricensis*-positive Mexican free-tailed bats in Oklahoma and a human case in Wisconsin. Our findings underscore the importance of improving recognition of *A. kelleyi* and its public health risk among extension educators, clinicians, public health entomologists, and pest control professionals.

## Introduction

Argasid ticks (Ixodida: Argasidae), commonly known as soft ticks, occur worldwide and pose public health and veterinary threats as vectors of infectious agents (1, 2). Unlike ixodid (hard) ticks, soft ticks are nidicolous and typically complete a bloodmeal in less than an hour (2). Consequently, soft tick behavior makes them difficult to detect, and they are rarely incorporated into routine tick surveillance programs. Historically, human encounters with argasid ticks in the United States have been associated with rural settings, cabins, and occupations or recreational activities involving caves (3). Soft ticks are an emerging threat as they have recently been documented in urban green spaces in the southwestern United States and Mexico, with *Ornithodoros turicata* recently reported feeding on a resident in an apartment in Austin, Texas (4, 5). *Alectorobius kelleyi*, formerly *Carios kelleyi* or *Ornithodoros kelleyi*, is one species of particular importance to human exposure since this bat-associated soft tick is commonly found in peridomestic settings throughout North America (6).

*Alectorobius kelleyi* has been reported from more than 30 U.S. states as well as Canada, Mexico, Cuba, and Costa Rica (7, 8). This species primarily parasitizes bats but will also feed on humans (9, 10). While nymphs and adults feed rapidly, larvae may remain attached to a host for up to 20 days (11). Consequently, bats roosting in homes and other structures can establish persistent *A. kelleyi* infestations. When bats abandon or are excluded from a roost, ticks may disperse throughout the structure in search of alternative hosts, increasing the likelihood of human exposure.

*Alectorobius kelleyi* is associated with several bacterial taxa of public health interest, including spotted fever group *Rickettsia, Borrelia,* and *Bartonella henselae* (7, 12–15). Multiple *Rickettsia* species, including *Rickettsia belli*-like organisms, *Rickettsia lusitaniae*, and an unnamed spotted fever group *Rickettsia* endosymbiont, have been detected in *A. kelleyi* (7, 12, 14). However, none of these *Rickettsia* have been associated with human disease. Similarly, *Bartonella henselae* has been reported only once in *A. kelleyi*, and the epidemiologic significance of this finding remains unclear (12).

In contrast, the strongest evidence linking *A. kelleyi* to a potential human pathogen involves *Borrelia johnsonii*, a relapsing fever spirochete that has been repeatedly detected in *A. kelleyi* populations throughout the United States (12, 14–16). Although the organism has been visualized in tick tissues, it has not been isolated in culture, and its pathogenic potential remains poorly understood. Notably, *B. johnsonii* DNA was detected in the blood of an acutely febrile patient in Wisconsin, suggesting that the organism may be capable of infecting humans and potentially causing disease (16).

To better define the distribution of *B. johnsonii* and generate additional genomic resources, we conducted passive surveillance of *A. kelleyi* ticks collected from peridomestic infestations across the United States. Here, we report pathogen screening and mitochondrial genome sequencing of *A. kelleyi* collected from human dwellings in Nebraska, Pennsylvania, and Wisconsin. We provide new insights into *A. kelleyi* population structure from mitochondrial genome analyses and unexpectedly identified the relapsing fever spirochete *Borrelia puertoricensis* in ticks from Nebraska, while finding no *B. johnsonii*-positive ticks. Our findings add further evidence of *B. puertoricensis’* association with bats in the United States and provide a potential arthropod vector to a locally acquired human case of *B. puertoricensis* reported in Wisconsin (17–19).

## Materials and Methods

For detailed methods, see **Appendix**. All sequence data generated in this study was submitted to GenBank under BioProjects PRJNA1513748 and PRJNA1541566.

### Tick Collections and Morphological Classification

Tick specimens were collected by residents in their homes and submitted either to the Wisconsin Department of Health Services, Nebraska Extension in Douglas-Sarpy Counties, or directly to Baylor College of Medicine (BCM). We performed morphological characterization at BCM using a Zeiss Stemi 508c stereomicroscope. We performed species classification using previously published morphologic keys (8, 20).

### Genomic DNA Extraction

We performed genomic DNA extraction from individual ticks using either Qiagen’s DNeasy Blood and Tissue extraction following manufacturer’s directions or a phenol-chloroform extraction method as previously described (21). For both protocols, Qiagen’s EB elution buffer was used for elution or DNA resuspension.

### Mitogenome Sequencing and Analysis

To understand how the *A. kelleyi* samples were genetically related, we sequenced and analyzed whole mitogenomes using our previously described assay with modifications (see **Appendix**) (22). Amplicons were sequenced with Oxford Nanopore Technologies sequencing through either Plasmidsaurus or Quintara and assembled as previously described (22). An *A. kelleyi* mitogenome was also assembled with MitoZ from a publicly available metagenomic dataset (SRA accession: SRR23908069); this assembly served as the annotation reference for sequenced mitogenomes (14). Using the mitogenomes generated in this study, the SRR23908069 mitogenome, and other *Alectorobius* species, we inferred a maximum-likelihood tree using IQ-TREE2. With the lack of geographically diverse, publicly available mitogenome sequences, we also performed a phylogenetic analysis of a 581bp fragment of the *cox1* gene using IQ-TREE2.

### Pathogen Screening

We tested for *Rickettsia* spp. and *Borrelia* spp. bacteria using genus-specific probe-based real time PCR assays: panR8 (pan-*Rickettsia*) and pan*Borrelia* assays (16, 23). For *Rickettsia-*positive samples, we PCR amplified and nanopore sequenced partial *outermembrane protein A* (*ompA*) gene sequence. For *Borrelia*-positive samples, we PCR amplified and nanopore sequenced the *flagellin B* (*flaB*) gene, *glycerophosphodiester phosphodiesterase* (*glpQ*) gene, and the 16S-23S intergenic spacer region (IGS) locus. The PCR oligos and reaction conditions are outlined in **Appendix Table 1**. Phylogenetic analysis of the above gene sequences, using IQ-TREE2, was performed to determine the species.

**Table 1.** Ticks Submitted to BCM for Analysis.

| **Sample** | **Life Stage** | **Collection Date** | **Location** |
|---|---|---|---|
| PA_nymph01 | nymph | 18-Nov-2022 | USA:PA, Bucks County |
| WI_male01 | male | 18-Nov-2022 | USA:WI, Cumberland |
| WI_female01* | female | 18-Nov-2022 | USA:WI, Cumberland |
| WI_nymph01 | nymph | Jul-2022 | USA:WI, Cumberland |
| WI_Tomah01 | female | 26-Sept-2025 | USA:WI, Tomah |
| WI_Tomah02 | male | 26-Sept-2025 | USA:WI, Tomah |
| WI_TomahST | nymph | 26-Sept-2025 | USA:WI, Tomah |
| WI_Pardeeville01 | female | 3-Apr-2026 | USA:WI, Pardeeville |
| WI_Kewaunee01 | female | 10-Sept-2025 | USA:WI, Kewaunee |
| NE_nymph01 | nymph | Dec-2021 | USA:NE, Omaha |
| NE_nymph02 | nymph | Dec-2021 | USA:NE, Omaha |
| NE_nymph03 | nymph | Dec-2021 | USA:NE, Omaha |
| NE_nymph04 | nymph | Dec-2021 | USA:NE, Omaha |
| NE_nymph05 | nymph | Dec-2021 | USA:NE, Omaha |
| NE_female01 | female | 25-June-2022 | USA:NE, Omaha |
| NE_female02 | female | Dec-2021 | USA:NE, Omaha |
| NE_male01 | male | Feb-2022 | USA:NE, Omaha |

\*This tick was sent to BCM alive and has been stored in our insectary and not fed for over three years. As of 2026-Oct-21, the tick is still alive and active.

### Metagenomic Sequencing and Analysis

We performed metagenomic sequencing for two *Borrelia*-positive ticks (NE_male01 and NE_female01) to gain better genetic insight and confidence in the identification of the species. One sample (NE_male01) had a limited amount of genomic DNA available and was whole-genome amplified using Qiagen’s REPLI-g UltraFast Mini kit. The DNA samples were Illumina paired-end sequenced using a NovaSeq (SeqCenter, Pittsburgh, USA). Metagenomic analysis was performed using Kraken2, which identified >100k *Borrelia* read pairs in the NE_male01 sample. We isolated the *Borrelia* reads by mapping the read data against a selection of *Borrelia* genome assemblies (**Appendix Table 2**). Isolated reads were assembled using SPAdes and annotated using the National Center for Biotechnology Information’s prokaryotic genome annotation pipeline. We performed a phylogenomic analysis with other relapsing fever *Borrelia* assemblies using Panaroo and IQ-TREE2 (**Appendix Table 3**). Relapsing fever *Borrelia* plasmid families were identified as previously described (24).

**Table 2.** *Borrelia puertoricensis* OMA Assembly Coverage of *B. puertoricensis* SUM Reference Assembly.

| **Reference RefSeq Accession** | **Reference Replicon Name** | **Reference Size (bp)** | **# of Contigs Mapped to Reference** | **Reference Bases Covered by Contigs (bp)** | **% of Reference Recovered** |
|---|---|---|---|---|---|
| NZ_CP075379.1 | Chromosome | 927,759 | 123 | 898,429 | 96.8 |
| NZ_CP075390.1 | lp10 | 10,202 | 2 | 4,970 | 48.7 |
| NZ_CP075392.1 | lp25 | 24,508 | 18 | 17,793 | 72.6 |
| NZ_CP075380.1 | cp27 | 26,947 | 1 | 547 | 2.0 |
| NZ_CP075381.1 | cp28-1 | 28,421 | 7 | 9,252 | 32.6 |
| NZ_CP075383.1 | cp29-1 | 29,166 | 1 | 367 | 1.3 |
| NZ_CP075384.1 | cp29-2 | 28,558 | 5 | 6,562 | 23.0 |
| NZ_CP075393.1 | lp29-1 | 29,211 | 14 | 13,018 | 44.6 |
| NZ_CP075394.1 | lp29-2 | 28,704 | 18 | 14,708 | 51.2 |
| NZ_CP075385.1 | cp30 | 30,125 | 7 | 6,800 | 22.6 |
| NZ_CP075395.1 | lp35 | 34,741 | 11 | 13,141 | 37.8 |
| NZ_CP075396.1 | lp39 | 39,328 | 11 | 15,055 | 38.3 |
| NZ_CP075397.1 | lp41 | 41,322 | 21 | 27,273 | 66.0 |
| NZ_CP075398.1 | lp46 | 45,938 | 9 | 18,600 | 40.5 |
| NZ_CP075399.1 | lp47 | 47,280 | 8 | 31,995 | 67.7 |
| NZ_CP075400.1 | lp57 | 56,673 | 27 | 24,089 | 42.5 |
| NZ_CP075386.1 | cp59-1 | 58,974 | 14 | 17,935 | 30.4 |
| NZ_CP075387.1 | cp59-2 | 58,538 | 9 | 8,905 | 15.2 |
| NZ_CP075388.1 | cp60 | 59,540 | 3 | 10,060 | 16.9 |
| NZ_CP075389.1 | cp61 | 60,640 | 1 | 8,795 | 14.5 |
| NZ_CP075401.1 | lp65 | 64,804 | 17 | 30,110 | 46.5 |
| NZ_CP075391.1 | lp110 | 109,607 | 23 | 94,638 | 86.3 |
| NZ_CP075382.1 | cp28-2 | 27,593 | 0 | 0 | 0.0 |

**Table 3.** Average Nucleotide Identities of *Borrelia* sp. Chromosomes.

|  | *B. turicatae* BTE5EL | *B. turicatae* BTCAM1 | *B. turicatae* 91E135 | *B. venezuelensis* RMA01 | *B. parkeri* SLO | *B. puertoricensis* SUM | *B. puertoricensis* CAU1 | *B. puertoricensis* OMA | *Borrelia* sp. MN22-0132 | *Ca.* Borrelia fainii Qtaro | *B. coriaceae* Co53 | *B. nietonii* YOR | *B. hermsii* DAH | B. anserina BA2 |
|---|---|---|---|---|---|---|---|---|---|---|---|---|---|---|
| *B. tuciatae* BTE5EL |  |  |  |  |  |  |  |  |  |  |  |  |  |  |
| *B. turicatae* BTCAM1 | 99.77 |  |  |  |  |  |  |  |  |  |  |  |  |  |
| *B. turicatae* 91E135 | 99.79 | 99.77 |  |  |  |  |  |  |  |  |  |  |  |  |
| *B. venezuelensis* RMA01 | 99.43 | 99.42 | 99.44 |  |  |  |  |  |  |  |  |  |  |  |
| *B. parkeri* SLO | 97.47 | 97.46 | 97.46 | 97.37 |  |  |  |  |  |  |  |  |  |  |
| *B. puertoricensis* SUM | 96.30 | 96.30 | 96.30 | 96.23 | 96.20 |  |  |  |  |  |  |  |  |  |
| *B. puertoricensis* CAU1 | 96.30 | 96.27 | 96.31 | 96.20 | 96.17 | 99.83 |  |  |  |  |  |  |  |  |
| ***B. puertoricensis* OMA** | **96.43** | **96.42** | **96.44** | **96.35** | **96.32** | **99.09** | **99.11** |  |  |  |  |  |  |  |
| *Borrelia* sp. MN22-0132 | 96.49 | 96.49 | 96.49 | 96.41 | 96.39 | 99.16 | 99.17 | **99.88** |  |  |  |  |  |  |
| *Ca.* Borrelia fainii Qtaro | 95.98 | 95.98 | 96.00 | 95.93 | 95.89 | 95.54 | 95.55 | **95.60** | 95.66 |  |  |  |  |  |
| *B. coriaceae* Co53 | 88.90 | 88.91 | 88.90 | 88.84 | 88.89 | 88.51 | 88.50 | **88.49** | 88.58 | 88.30 |  |  |  |  |
| *B. nietonii* YOR | 90.67 | 90.65 | 90.69 | 90.55 | 90.61 | 90.03 | 90.04 | **90.10** | 90.15 | 89.98 | 88.25 |  |  |  |
| *B. hermsii* DAH | 90.69 | 90.71 | 90.71 | 90.59 | 90.64 | 90.04 | 90.04 | **90.08** | 90.13 | 89.92 | 88.30 | 96.42 |  |  |
| B. anserina BA2 | 87.73 | 87.70 | 87.73 | 87.57 | 87.71 | 87.32 | 87.33 | **87.27** | 87.32 | 87.26 | 85.92 | 88.03 | 88.05 |  |

### Bloodmeal Analysis

We performed bloodmeal analysis using vertebrate 12S ribosomal DNA PCR and sequencing (25). The PCR was performed on the whole-genome amplified NE_male01 sample and on the NE_female01 genomic DNA sample. The amplicons were sequenced using Oxford Nanopore Technologies’ Mk1D device, amplicon sequence variants were generated with savont, and taxonomically classified with BLASTn.

## Results

### Peridomestic Argasid Ticks were Collected in Residences in Nebraska, Pennsylvania, and Wisconsin between 2021 and 2026

Between 2021 to 2026, 17 argasid ticks were collected from residences in Pennsylvania, Wisconsin, and Nebraska (**Table 1**). The Nebraska sample collections were of particular interest since they were from a prolonged infestation in an apartment. This infestation was first recognized in March 2021 when an apartment tenant discovered an argasid tick in their bed sheets. The tick was submitted to the Northeast Wildlife DNA Laboratory for identification and pathogen screening and was reported as an unengorged *Ornithodoros* sp. female tick that was negative for all pathogens tested (see list in **Appendix**). The tenant continued to encounter argasid ticks within the apartment and in the building’s stairwell. Pest control personnel also documented the presence of bats in the stairwell. In August 2021, a deltamethrin-based insecticide was applied to the stairwell and apartment baseboards; however, ticks continued to be found between November and December 2021, prompting a second application. The infestation was reported to the Douglas-Sarpy Counties Extension office in December 2021, after which the tenant began collecting ticks for further investigation. Overall, the resident reported 40 ticks to the Douglas-Sarpy County Extension office between March 2021 and July 2022, prior to moving from the apartment at the end of July 2022. Baylor College of Medicine was contacted to assist with tick identification and pathogen testing.

### Morphological and Molecular Analysis Identified the Collected Ticks as A. kelleyi

Stereomicroscopy and whole-mitogenome sequencing were used to identify ticks. Morphological examination identified all specimens as *A. kelleyi* (**Table 1**), and the life stage of each tick was determined (**Figure 1A-B**). Whole-mitogenome amplification and sequencing was attempted for 13 samples, yielding five complete and one near-complete (∼99.9% assembled) mitogenomes for phylogenetic analysis (**Figure 1C**). Since *A. kelleyi* mitogenomes are absent on GenBank, we assembled a reference mitogenome using metagenomic data from a larva collected in New York (14). All mitogenomes generated in this study clustered with the New York reference, supporting their classification as *A. kelleyi*. The Nebraska samples formed a distinct, well-supported clade separate from more eastern collections.

**Figure 1.**
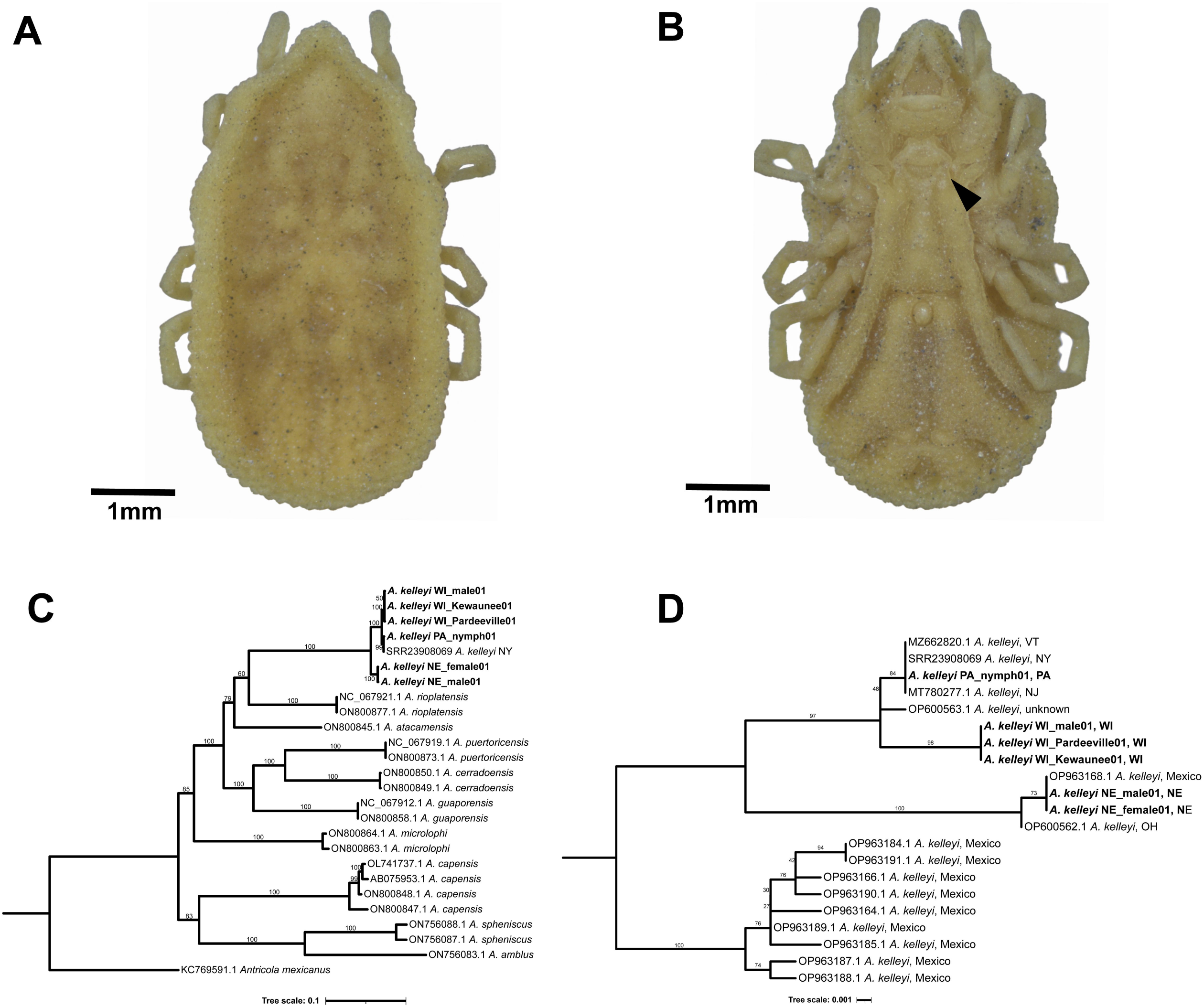
Morphological and molecular classification identified the argasid ticks as *Alectorobius kelleyi*. A representative specimen from the Nebraska infestation is shown in dorsal (**A**) and ventral views (**B**) both at 16x magnification. This specimen is a female as evidenced by the symmetrical genital aperture (black arrowhead in **B**). Whole mitogenome phylogenetic analysis (**C**) clustered the *A. kelleyi* samples generated in this study together in relation to other *Alectorobius* spp. The bootstrap support is indicated in percents on the branches from 10,000 ultrafast bootstrap replicates. Phylogenetic analysis of a 581bp fragment of the *cox1* gene (**D**) indicated three well supported clades with the location of the sample indicated in the tip label (NE, Nebraska; NJ, New Jersey; NY, New York; OH, Ohio; PA; Pennsylvania; VT, Vermont; WI, Wisconsin). Branch supports for this tree represent percentages of 1,000 ultrafast bootstrap replicates. Samples generated in this study are indicated with bold tips. GenBank identifiers are included in tip labels for publicly available sequences. The tree scales for both trees indicate substitutions per site. The background of (**A**) and (**B**) was removed using Adobe PhotoShop 2025. The original images can be found in **Appendix** Figure 1.

Analysis of a partial *cox1* dataset incorporating publicly available North American *A. kelleyi* sequences identified three well-supported clades (**Figure 1D**): a Mexico-only clade, a clade containing Nebraska, Ohio, and Mexican samples, and a clade comprising New Jersey, New York, Pennsylvania, Wisconsin, and Vermont samples. Pairwise sequence comparisons for both whole mitogenomes (**Figure 2**) and *cox1* fragments supported these groupings (**Appendix Figure 2**). Nebraska mitogenomes were 99.9% identical to each other but shared only 96.5%-96.8% identity with more eastern samples. Sequence identity exceeded 99% within geographic groups for both whole-mitogenome and *cox1* datasets.

**Figure 2.**
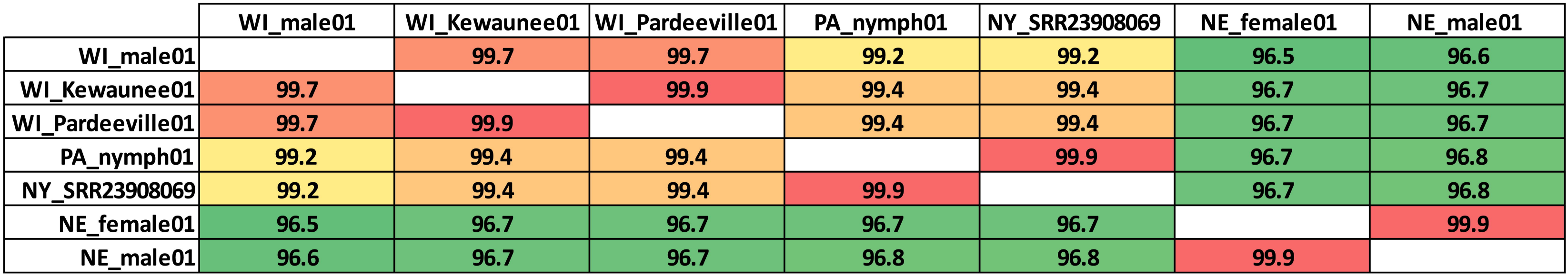
Pair-wise alignment of whole *A. kelleyi* mitogenomes highlights genetic diversity in *A. kelleyi* ticks. Whole-mitogenome sequences were aligned with MAFFT and the percent sequence identity between each alignment are reported in this heatmap. GenBank identifiers and state of collection are indicated in the sample name (NE, Nebraska; NY, New York; PA, Pennsylvania; WI, Wisconsin). The percentages scale sequence identity from red (more identical) to green (less identical).

### Pathogen Screening Detected Rickettsial Endosymbionts and B. puertoricensis

We assessed the presence of potential pathogens in the *Borrelia* or *Rickettsia* genera by using genus-specific real-time PCR assays. Nearly all ticks tested (12/13, 92.3%) were positive for *Rickettsia* spp. bacteria. A phylogenetic analysis of partial outer membrane protein A, *ompA*, gene sequences identified three and one *Rickettisa* spp.-positive sample from Nebraska and Wisconsin, respectively (**Figure 3A**). The positive samples clustered within the spotted fever group *Rickettsia* and were related to a suspected rickettsial endosymbiont previously reported in *A. kelleyi* (8, 13, 15). Two of the 12 ticks (16.6%) were positive for *Borrelia* spp. bacteria: one male and one female from the Nebraska infestation. A Phylogenetic analysis of the *flaB* gene **(Figure 3B**), *glpQ gene* (**Figure 3C**), and IGS sequence determined the species (**Figure 3D**). Both the male and female samples’ IGS sequence amplified, but *flaB* and *glpQ* only amplified in the male sample. Phylogenetic analysis of these gene targets indicated the species was likely *B. puertoricensis*. Sequences from the *flaB*, *glpQ*, and IGS loci clustered closely with those from a *Borrelia* clinical isolate obtained in Wisconsin (17, 18), and other *B. puertoricensis* sequences.

**Figure 3.**
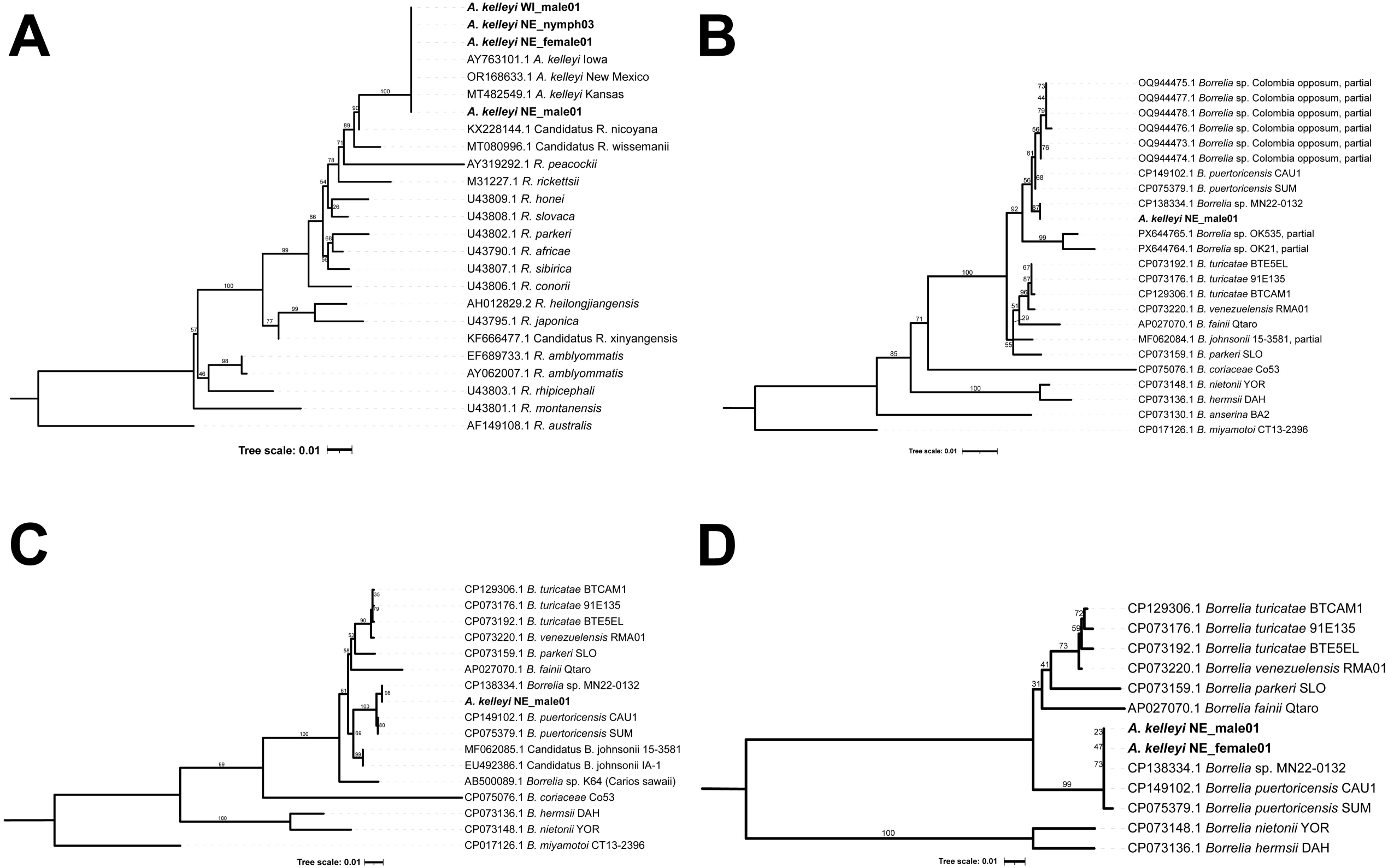
Phylogenetic analysis of microbial gene targets identified a rickettsial endosymbiont and *Borrelia puertoricensis* in *A. kelleyi* ticks. Maximum-likelihood trees were inferred for partial *Rickettsia ompA* (**A**), full-length *Borrelia flaB* (**B**), full-length *Borrelia glpQ* (**C**), and the IGS region (**D**). The sequences generated in this study are indicated by bold text. Bootstrap support is indicated on branches and represents the percentage of 1,000 ultrafast boot strap replicates. Tree scales represent substitutions per site.

### Metagenomic Sequencing Recovered ∼68% of the B. puertoricensis Genome from the NE_male01 Sample

To gain more insight into the genetic relationship between the *Borrelia*-positive *A. kelleyi* samples and other *B. puertoricensis* isolates, we performed metagenomic sequencing on the two ticks. Limited DNA from NE_male01 required whole-genome amplification before sequencing. Sequencing the negative whole-genome amplification control produced no reads, confirming that contamination was not present in those reactions. The NE_female01 specimen was sequenced directly from isolated genomic DNA. We used Kraken2 with NCBI’s core_nt database to taxonomically classify the metagenomic read data. This taxonomic classification indicated that the NE_male01 specimen had 211.7 *Borrelia* read pairs per million total read pairs. The NE_female01 specimen only had 0.5 *Borrelia* read pairs per million total read pairs.

Using a read recruitment and assembly strategy against a *Borrelia* reference dataset, we generated a metagenomic assembly from the NE_male01 sample. This assembly, hereafter referred to as *B. puertoricensis* OMA, was 1.4 megabases in size comprised of 263 contigs. The *B. puertoricensis* OMA contigs covered ∼68% of the *B. puertoricensis* SUM reference genome (**Table 2**), with the 96.8% of chromosome covered. Relapsing fever spirochetes have three conserved linear plasmid families (F6, F27, and F28), which had 86.3%, 48.7%, and 67.7% of reference replicon coverage, respectively (26).

Average nucleotide analysis (ANI) of *B. puertoricensis* OMA’s chromosome and phylogenomic analysis were performed to confirm the species identity of this organism. ANI analysis of chromosomes from nine different relapsing fever spirochete species and 14 different isolates indicated that *B. puertoricensis* OMA’s chromosome shared the highest ANI to a relapsing fever spirochete isolate from a patient in Wisconsin: *Borrelia* sp. MN22-0132 (ANI: 99.88%) (**Table 3**). *Borrelia* sp. MN22-0132 and *B. puertoricensis* OMA had an ANI of ∼99.1% when compared to either *B. puertoricensis* SUM or CAU1 isolates. Phylogenomic analysis of *B. puertoricensis* OMA with 14 relapsing fever isolates from nine different relapsing fever spirochete species recapitulated the ANI findings and supported the close genetic relationship between *B. puertoricensis* OMA and *Borrelia* sp. MN22-0132 (**Figure 4**).

**Figure 4.**
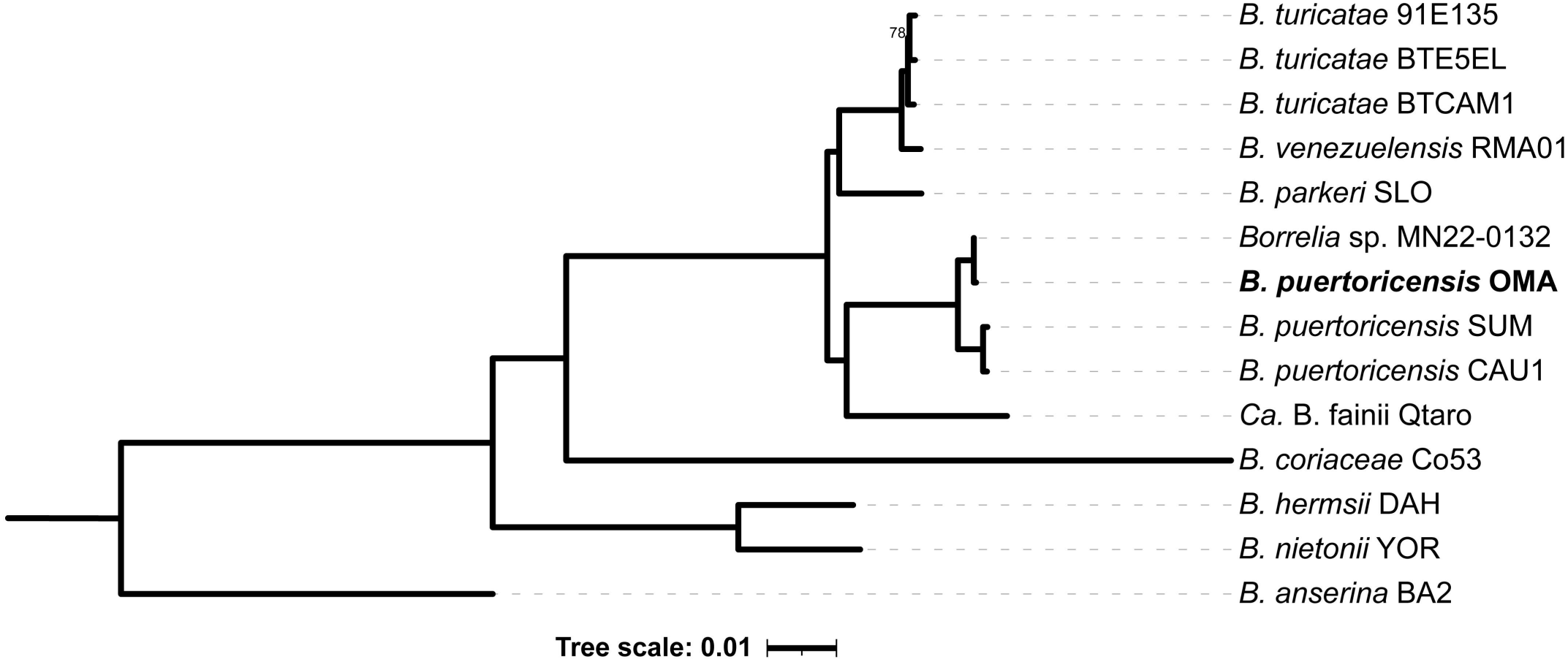
Phylogenomic analysis of *B. puertoricensis* from Nebraska *A. kelleyi* confirms its identification. A maximum likelihood tree was inferred using 721 single-copy core genes (747,865 nucleotide sites) across nine different relapsing fever *Borrelia* spp. with IQ-TREE2 using an edge-linked partitioning scheme with 1,000 ultrafast bootstrap replicates. Bootstrap replicate values less than 100% are shown on the branches. The tree scale indicates substitutions per site. The genome generated in this study (*B. puertoricensis* OMA) is bolded.

We further characterized the *B. puertoricensis* OMA genome by examining the relapsing fever spirochete plasmid families present using PF32 gene analysis (**Table 4**). Compared to the only complete genome assemblies of *B. puertoricensis*, isolates SUM and CAU1, *B. puertoricensis* OMA had a distinct plasmid family profile. Unfortunately, *Borrelia* sp. MN22-0132 only has a chromosome sequence publicly available which precluded plasmid comparisons.

**Table 4.** Plasmid Family Comparisons between *B. puertoricensis* Genome Assemblies.

| **Plasmid Family** | ***B. puertoricensis* SUM** | ***B. puertoricensis* CAU1** | ***B. puertoricensis* OMA** |
|---|---|---|---|
| **F1** | present | present | not detected |
| **F2** | present | present | present |
| **F3** | present | present | not detected |
| **F4** | present | absent | not detected |
| **F5** | absent | present | present |
| **F6\*** | present | present | present |
| **F7** | present | absent | not detected |
| **F8** | present | present | present |
| **F9** | present | present | present |
| **F10** | present | present | present |
| **F12** | absent | present | present |
| **F13** | absent | present | present |
| **F14** | present | absent | present |
| **F15** | present | present | not detected |
| **F16** | present | absent | present |
| **F18** | present | present | not detected |
| **F19** | absent | present | present |
| **F20** | present | present | present |
| **F21** | present | absent | not detected |
| **F22** | present | absent | not detected |
| **F24** | present | absent | not detected |
| **F25** | absent | present | present |
| **F26** | present | absent | not detected |
| **F27\*** | present | present | present |
| **F28\*** | present | present | present |
| **F29** | present | absent | not detected |
| **F31** | absent | present | not detected |
| **F32** | absent | present | present |

\*conserved linear replicon

### Bloodmeal Analysis Identified Vertebrate Hosts of B. puertoricensis-positive A. kelleyi Ticks

Using 12S PCR analysis, we determined bloodmeal hosts of the *B. puertoricensis*-positive *A. kelleyi* ticks. The NE_male01 whole-genome amplified sample had a single classifiable12S amplicon sequence variant (ASV) that had a top BLASTn hit of big brown bat (*Eptesicus fuscus*, BK063052.1, 100% sequence identity). The NE_female01 sample had four classifiable 12S ASVs: house mouse (*Mus musculus*, PV739044.1, 100% sequence identity), human (*Homo sapiens*, PV559359.1, 100% sequence identity), big brown bat (*Eptesicus fuscus*, BK063052.1, 100% sequence identity), and dog (*Canis lupus familiaris*, PP454658.1, 100% sequence identity). The whole-genome amplification negative control and 12S PCR negative controls did not yield any 12S ASVs, but the extraction negative control associated with these samples did yield a human 12S ASV; therefore, we are not confident that NE_female01 fed on a human.

## Discussion

As part of surveillance efforts targeting peridomestic argasid ticks collected across the United States between 2021 and 2026, we morphologically and molecularly identified specimens as *A. kelleyi* bat ticks. We identified distinct clades of *A. kelleyi* based on mitogenome-related sequences. The ticks were also screened for bacterial pathogens, and we molecularly identified the presence of both a *Rickettsia* sp. and *B. puertoricensis*. Both spotted fever group *Rickettsia* and *Rickettsia belli*-like species have been reported in *A. kelleyi* ticks previously (7, 12–14), but their role in human disease is unknown. The detection of a *B. puertoricensis* in *A. kelleyi* ticks in Nebraska between 2021-2022 is noteworthy because it temporally coincided with a locally acquired human case in Wisconsin and the detection of this species in the blood of Mexican free-tailed bats in Oklahoma (17, 18).

*Borrelia puertoricensis* is a relapsing fever spirochete originally isolated and characterized from its tick vector, *Alecotorobius puertoricensis,* from Panama in 2018 (27). Since then, it has been detected in the blood of opossums (*Didelphis marsupialis*) in Colombia (28), in the blood of Mexican free-tailed bats in Oklahoma (19), isolated from *A. puertoricensis* ticks in Mexico (29), and isolated from the blood of a human patient in Wisconsin (17, 18). Although *A. puertoricensis* is known to infest human dwellings and feed on humans (27, 30, 31), definitive evidence linking *B. puertoricensis* to human disease has remained limited. While there are historical reports of human relapsing fever infections in Panama, these infections were originally attributed to transmission from *Alectorobius talaje* (32). Subsequent studies have questioned the taxonomic identification of these ticks because they were based solely on adult specimens, yet *A. talaje* and *A. puertoricensis* are only differentiated at the larval stage (33). These findings raise the possibility that historical human infection cases may have involved *A. puertoricensis* and *B. puertoricensis*. The recent report from the Centers for Disease Control and Prevention of an isolate of *B. puertoricensis* from a patient underscores the risk of spillover of *B. puertoricensis* from bat ticks collected inside human dwellings (17, 18).

We conservatively classified the *Borrelia* detected in this study as a distinct bat-associated genotype of *B. puertoricensis*. This is because an ANI of 99.1% is generally considered the same prokaryotic species (34), yet several relapsing fever *Borrelia* spp. exhibit high chromosomal sequence identity (>99.0% ANI) despite differences in vector and host competence (e.g., *B. duttonii*, *B. recurrentis*, and *B. crocidurae* (35, 36); *B. turicatae* and *B. venezuelensis* (24)). Species designation has historically relied on presumed vector specificity, whereby each soft tick species is associated with a single *Borrelia* species (37). However, vector specificity is likely nuanced and is not absolute because there are noted exceptions with transmission. For example, multiple *Borrelia* species can be transmitted by a single tick species (e.g. *Ornithodoros hermsi* with *Borrelia hermsii* and *Borrelia nietonii*) (38). Also, individual *Borrelia* species can be vectored by multiple tick species (e.g. *Borrelia anserina* with *Argas arboreus* and *Argas persicus*) (39). Genomic criteria for species delineation among soft tickborne relapsing fever borreliae remain poorly defined due to limited data characterizing intraspecific genomic variation. An integrated functional taxonomic approach with comparative genomic analyses and vector-host competence studies is needed to confirm the species identification of the MN22-0132 human isolate as *B. puertoricensis*.

Vertebrate 12S sequencing of *B. puertoricensis*-positive *A. kelleyi* provided insight into bloodmeal hosts and the potential vertebrate reservoirs where these ticks may have acquired *B. puertoricensis*. Excluding human DNA, which was likely a contaminant, bloodmeal analysis identified big brown bat (*Eptesicus fuscus*), house mouse (*Mus musculus*), and dog (*Canis lupus familiaris*) DNA in *A. kelleyi* ticks. Of these hosts, house mice are the least likely to contribute substantially to maintenance of *B. puertoricensis*. Experimental studies have shown that inbred and outbred mouse strains are difficult to infect with *B. puertoricensis,* and genetic or chemical immunosuppression is needed for infection (27, 29). Dogs are susceptible to infection with relapsing fever spirochetes and cannot be excluded as a potential source of infection for *A. kelleyi* (40, 41). However, dog DNA was detected in only one of the two *B. puertoricensis*-positive ticks. The bat species identified in our analysis (big brown bat, *E. fuscus*) is not known for extensive seasonal migrations with a limited range of ∼290km (42). Nebraska has 13 resident bat species but long-distance migratory species such as Mexican free-tailed bats are uncommon in the state (43, 44). While we cannot confirm that the *B. puertoricensis* came from feeding on big brown bats, the recent detection of *B. puertoricensis* DNA in Mexican free-tailed bats from Oklahoma suggests that multiple bat species could circulate bat-associated *B. puertoricensis*.

Vector-host dynamics likely aid in the dispersal and maintenance of bat-associated relapsing fever spirochetes. These pathogens can be vertically transmitted (45–47), with infected female ticks producing offspring capable of infecting a host. Furthermore, while most argasid species engorge within five to 60 minutes, *A. kelleyi* larvae can blood feed up for 20 days (11). This is particularly important because relapsing fever spirochetes exhibit cyclical patterns of spirochetemia, with alternating periods of detectable and undetectable bacteremia. The *O. hermsi*-*B. hermsii* model indicated that during periods when spirochetes are undetectable in the blood, ticks failed to acquire and transmit the pathogens (48). Therefore, prolonged feeding of *A. kelleyi* larvae increases the potential for spirochete acquisition. Whether acquisition from bats or through transovarial transmission, an ecological scenario exists where long-distance migratory bat species (e.g. Mexican free-tailed bats) transport infected larvae over long distances (11). The introduction of infected *A. kelleyi* to local non-migratory bat populations through shared roost sites is likely to establish local transmission cycles.

Our genetic data provide preliminary support for long distance dispersal of *A. kelleyi* ticks. Our *cox1* analyses, using an admittedly limited sample size, identified three distinct *A. kelleyi* clades, including one that contained *A. kelleyi* ticks from Ohio, Nebraska, and Mexico. These data indicate connectivity across geographic regions. Expanded geographic sampling and population genomic studies of *A. kelleyi* are needed to better understand connectivity and dispersal among tick populations.

The role of *A. kelleyi* in the maintenance and transmission of bat-associated pathogens remains an important knowledge gap in vector-borne disease ecology. As obligate blood feeders, *A. kelleyi* routinely sample bat blood and may acquire, maintain, and transmit viral, bacterial, and parasitic pathogens circulating within these populations. This is important because the widespread distribution of *A. kelleyi*, its recent emergence in new areas of the United States, and its ability to infest human dwellings increase opportunities for human exposure to bat-associated pathogens (7, 8, 49, 50). Greater awareness and coordinated efforts among extension offices, physicians, pest management professionals, and public health agencies are needed better clarify the threat *A. kelleyi* poses to human health.

## Acknowledgements

Claude Opus 5.5 (Anthropic AI, claude.ai) was used for bash script development and debugging, and script commenting. The authors are solely responsible for the accuracy and originality of this manuscript. Computer scripts used in this work are available at https://github.com/kneubehl/akelleyi_surveillance.

The authors would like to thank Dury Nelson and Ilya Osipov, PhD for providing tick samples and the Texas Children’s Hospital William T. Schearer Center for Human Immunobiology for compute resources.

This work was supported in part by the National Institute of Allergy and Infectious Diseases grant AI191624 (JEL) and Lyda Hill Philanthropies (PJH).

## References

1. Hoogstraal H. Argasid and nuttalliellid ticks as parasites and vectors. Adv Parasitol. 1985;24:135–238.

2. Balashov YS. Bloodsucking ticks (Ixodoidea)-vectors of diseases of man and animals. Misc Publ Entomol Soc Am. 1972;8:161–376.

3. Dworkin MS, Schwan TG, Anderson DE, Jr. Tick-borne relapsing fever in North America. Med Clin North Am. 2002 Mar;86(2):417–33, viii–ix.

4. Filatov S, Mayes B, Gunter SM, Kneubehl AR, Lopez JE. Human exposure to spirochete-infected *Ornithodoros turicata* in a residential setting in the Austin, Texas Metropolitan Area. Open Forum Infect Dis. 2026.

5. Vázquez-Guerrero E, Paniagua-Campos G, Kneubehl AR, de Los Santos PE, Lopez JE, Ibarra JA. *Borrelia turicatae* in Ticks from Animals in a Public Park, Aguascalientes, Mexico. Emerging Infectious Diseases. 2026;32(5):816.

6. Mans BJ, Kelava S, Pienaar R, Featherston J, de Castro MH, Quetglas J, et al. Nuclear (18S-28S rRNA) and mitochondrial genome markers of Carios (Carios) vespertilionis (Argasidae) support Carios Latreille, 1796 as a lineage embedded in the Ornithodorinae: re-classification of the Carios sensu Klompen and Oliver (1993) clade into its respective subgenera. Ticks Tick Borne Dis. 2021 Jul;12(4):101688.

7. Nadolny RM, Kennedy AC, Rodgers JM, Vincent ZT, Cornman H, Haynes SA, et al. Carios kelleyi (Acari: Ixodida: Argasidae) Infected With Rickettsial Agents Documented Infesting Housing in Kansas, United States. J Med Entomol. 2021 Nov 9;58(6):2398–405.

8. Cooley RA, Kohls GM. The Argasidae of North America, Central America, and Cuba. Notre Dame, IN: The University Press; 1944.

9. Vargas VM. Occurrence of the bat tick *Ornithodoros* (*Alectorobius*) *kelleyi* Cooley & Kohls (Acari: Argasidae) in Costa Rica and its relation to human bites. Rev Biol Trop. 1984 Jun;32(1):103–7.

10. Gill JS, Rowley WA, Bush PJ, Viner JP, Gilchrist MJ. Detection of human blood in the bat tick *Carios* (*Ornithodoros*) *kelleyi* (Acari: Argasidae) in Iowa. J Med Entomol. 2004 Nov;41(6):1179–81.

11. Sonenshine DE, Anastos G. Observations on the life history of the bat tick *Ornithodoros kelleyi* (Acarina: Argasidae). The Journal of Parasitology. 1960 Aug;46:449–54.

12. Loftis AD, Gill JS, Schriefer ME, Levin ML, Eremeeva ME, Gilchrist MJ, et al. Detection of *Rickettsia*, *Borrelia*, and *Bartonella* in *Carios kelleyi* (Acari: Argasidae). J Med Entomol. 2005 May;42(3):473–80.

13. Harman PR, Mendell NL, Harman MM, Draney PA, Boyle AT, Gompper ME, et al. Science abhors a surveillance vacuum: Detection of ticks and tick-borne pathogens in southern New Mexico through passive surveillance. PLoS One. 2024;19(1):e0292573.

14. Occi JL, Price DC, Hall M, Campbell V, Stronsick S, Sullivan CF, et al. *Rickettsia* and relapsing fever *Borrelia* in *Alectorobius kelleyi* (Ixodida: Argasidae) from peri domestic bats in the northeastern United States. Ticks Tick Borne Dis. 2023 May;14(3):102157.

15. Schwan TG, Raffel SJ, Schrumpf ME, Gill JS, Piesman J. Characterization of a novel relapsing fever spirochete in the midgut, coxal fluid, and salivary glands of the bat tick *Carios kelleyi*. Vector Borne Zoonotic Dis. 2009 Dec;9(6):643–7.

16. Kingry LC, Anacker M, Pritt B, Bjork J, Respicio-Kingry L, Liu G, et al. Surveillance for and Discovery of *Borrelia* Species in US Patients Suspected of Tickborne Illness. Clin Infect Dis. 2018 Jun 1;66(12):1864–71.

17. Choat JL, Kingry LC. Borrelia sp. MN22-0132 chromosome, complete genome. 2025 [cited; Available from: https://www.ncbi.nlm.nih.gov/nuccore/NZ_CP138334.1

18. Pritt B. Personal communication, email, see Appendix. 2026.

19. Becker DJ, Dyer KE, Olbrys BL, Hightower MG, Allira M, Demory B, et al. Molecular detection of relapsing fever *Borrelia puertoricensis* in migratory Mexican free-tailed bats. mSphere. 2026 Jun 30;11(6):e0008526.

20. Lindquist EE, Galloway T, Artsob H, Lindsay L, Drebot M, Wood H, et al. A Handbook to the Ticks of Canada: Biological Survey of Canada; 2016.

21. Armstrong BA, Brandt KS, Goodrich I, Gilmore RD. Evaluation of immunocompetent mouse models for *Borrelia miyamoto*i infection. Microbiol Spectr. 2023;11(2):e04301–22.

22. Kneubehl AR, Muñoz-Leal S, Filatov S, de Klerk DG, Pienaar R, Lohmeyer KH, et al. Amplification and sequencing of entire tick mitochondrial genomes for a phylogenomic analysis. Sci Rep. 2022;12(1):1–13.

23. Kato CY, Chung IH, Robinson LK, Austin AL, Dasch GA, Massung RF. Assessment of real-time PCR assay for detection of *Rickettsia* spp. and *Rickettsia rickettsii* in banked clinical samples. J Clin Microbiol. 2013 Jan;51(1):314–7.

24. Kneubehl AR, Krishnavajhala A, Leal SM, Replogle AJ, Kingry LC, Bermúdez SE, et al. Comparative genomics of the Western Hemisphere soft tick-borne relapsing fever borreliae highlights extensive plasmid diversity. BMC Genom. 2022;23(1):1–22.

25. Humair PF, Douet V, Morán Cadenas F, Schouls LM, Van De Pol I, Gern L. Molecular identification of bloodmeal source in *Ixodes ricinus* ticks using 12S rDNA as a genetic marker. J Med Entomol. 2007 Sep;44(5):869–80.

26. Kneubehl AR, Lopez JE. Comparative genomics analysis of three conserved plasmid families in the Western Hemisphere soft tick-borne relapsing fever borreliae provides insight into variation in genome structure and antigenic variation systems. Microbiol Spectr. 2023;11(5):e00895–23.

27. Bermúdez SE, Armstrong BA, Domínguez L, Krishnavajhala A, Kneubehl AR, Gunter SM, et al. Isolation and genetic characterization of a relapsing fever spirochete isolated from *Ornithodoros puertoricensis* collected in central Panama. PLoS Negl Trop Dis. 2021 Aug;15(8):e0009642.

28. López Y, Faccini-Martínez Á A, Muñoz-Leal S, Contreras V, Calderón A, Rivero R, et al. *Borrelia puertoricensis* in opossums (*Didelphis marsupialis*) from Colombia. Parasit Vectors. 2023 Dec 4;16(1):448.

29. Vázquez-Guerrero E, Kneubehl AR, Reyes-Solís GC, Machain-Williams C, Krishnavajhala A, Estrada-de Los Santos P, et al. Use of a mouse model for the isolation of *Borrelia puertoricensis* from soft ticks. PLoS One. 2025;20(2):e0318652.

30. Bermudez SE, Castillo E, Pohlenz TD, Kneubehl A, Krishnavajhala A, Dominguez L, et al. New records of *Ornithodoros puertoricensis* Fox 1947 (Ixodida: Argasidae) parasitizing humans in rural and urban dwellings, Panama. Ticks Tick Borne Dis. 2017 Feb 05.

31. López Y, Robayo-Sánchez LN, Muñoz-Leal S, Aleman A, Arroyave E, Ramírez-Hernández A, et al. *Ornithodoros puertoricensis* (Ixodida: Argasidae) associated with domestic fowl in rural dwellings from Córdoba department, Caribbean Colombia. Front Vet Sci. 2021;8:704399.

32. Bates LB, Dunn LH, St. John JH. Relapsing fever in Panama: The human tick, *Ornithodoros talaje*, demonstrated to be the transmitting agent of relapsing fever in Panama by human experimentation. Am J Trop Med Hyg. 1921;1(4):183–210.

33. Venzal JM, Estrada-Pena A, Mangold AJ, Gonzalez-Acuna D, Guglielmone AA. The *Ornithodoros (Alectorobius) talaje* species group (Acari: Ixodida: Argasidae): description of *Ornithodoros (Alectorobius) rioplatensis* n. sp. from southern South America. J Med Entomol. 2008 Sep;45(5):832–40.

34. Jain C, Rodriguez RL, Phillippy AM, Konstantinidis KT, Aluru S. High throughput ANI analysis of 90K prokaryotic genomes reveals clear species boundaries. Nat Commun. 2018 Nov 30;9(1):5114.

35. Elbir H, Abi-Rached L, Pontarotti P, Yoosuf N, Drancourt M. African relapsing fever borreliae genomospecies revealed by comparative genomics. Front Public Health. 2014;2:43.

36. Lescot M, Audic S, Robert C, Nguyen TT, Blanc G, Cutler SJ, et al. The genome of *Borrelia recurrentis*, the agent of deadly louse-borne relapsing fever, is a degraded subset of tick-borne *Borrelia duttonii*. PLoS Genet. 2008;4(9):e1000185.

37. Davis GE. Species unity or plurality of the relapsing fever spirochetes. In: Moulton FR, editor. A symposium of relapsing fever in the Americas. Washington: American Association for the Advancement of Science; 1942. p. 41–7.

38. Policastro PF, Raffel SJ, Schwan TG. Cotransmission of divergent relapsing fever spirochetes by artificially infected *Ornithodoros hermsi*. Applied and Environmental Microbiology. 2011 Dec;77(24):8494–9.

39. Zaher MA, Soliman ZR, Diab FM. An experimental study of *Borrelia anserina* in four species of *Argas* ticks: 2. Transstadial survival and transovarial transmission. Zeitschrift für Parasitenkunde. 1977;53(2):213–23.

40. Esteve-Gasent MD, Snell CB, Adetunji SA, Piccione J. Serological detection of Tick-Borne Relapsing Fever in Texan Domestic Dogs. PLoS One. 2017;12(12):e0189786.

41. Gettings JR, Lopez JE, Krishnavahjala A, Armstrong BA, Thompson AT, Yabsley MJ. Antibodies to *Borrelia turicatae* in experimentally infected dogs cross-react with *Borrelia burgdorferi* serologic assays. J Clin Microbiol. 2019 Sep;57(9).

42. Mills RS, Barrett GW, Farrell MP. Population dynamics of the big brown bat (*Eptesicus fuscus*) in southwestern Ohio. J Mammal. 1975;56(3):591–604.

43. Genoways H. Extralimital records of the Mexican free-tailed bat (*Tadarida brasiliensis mexicana*) in the central United States and their biological significance. Transactions of the Nebraska Academy of Sciences. 2000;26:85–96.

44. Genoways HH, Hoffman JD, Freeman P, Geluso KN, Benedict RA, Huebschman JJ. Mammals of Nebraska: checklist, key, and bibliography. Bulletin of the University of Nebraska State Museum. 2008;23.

45. Jorge FR, de Oliveira G, Silito IS, Martins MP, Muñoz-Leal S, Labruna MB. Transstadial and transovarial perpetuations of *Borrelia venezuelensis* in *Ornithodoros rudis*, with demonstration of vector competence. Exp Appl Acarol. 2026;96(3):42.

46. Schwan TG, Raffel SJ. Transovarial Transmission of *Borrelia hermsii* by Its Tick Vector and Reservoir Host *Ornithodoros hermsi*. Microorganisms. 2021 Sep 17;9(9).

47. Filatov S, Krishnavajhala A, Lopez JE. Autogenous reproduction by *Ornithodoros turicata* (Ixodida: Argasidae) females and vertical transmission of the tick-borne pathogen *Borrelia turicatae* (Spirochaetales: Borreliaceae). Appl Environ Microbiol. 2023;89(11):e01032–23.

48. Lopez JE, McCoy BN, Krajacich BJ, Schwan TG. Acquisition and subsequent transmission of *Borrelia hermsii* by the soft tick *Ornithodoros hermsi*. Journal of Medical Entomology. 2011 Jul;48(4):891–5.

49. Sullivan CF, Occi JL, Brennan JR, Robbins RG, Skinner M, Bennett AB, et al. First Report of the Bat Tick *Carios kelleyi* (Acari: Ixodida: Argasidae) From Vermont, United States. J Med Entomol. 2022 Mar 16;59(2):784–7.

50. Occi JL, Hall M, Egizi AM, Robbins RG, Fonseca DM. First Record of *Carios kelleyi* (Acari: Ixodida: Argasidae) in New Jersey, United States and Implications for Public Health. J Med Entomol. 2021 Mar 12;58(2):939–42.

