## Appendix for "Molecular Surveillance of Peridomestic Argasid Ticks Reveals *Borrelia puertoricensis* Infected *Alectorobius kelleyi* Bat Ticks in Nebraska, USA"

**Extended Materials and Methods**

*Northeast Wildlife DNA Laboratory Pathogen Testing*

The Northeast Wildlife DNA Laboratory performed PCR testing on and released results for the submitted tick sample for the following microbes: *Borrelia burgdorferi*, *Anaplasma phagocytophilum*, *Bartonella* general species, *Ehrlichia chaffeensis*, *Rickettsia* general species, *Francisella tularensis, Borrelia miyamotoi*, *Borrelia lonestari*, *Mycoplasma* general species, *Borrelia* general species, *Ehrlichia ewingii*, *Rickettsia amblyommii*, *Rickettsia* *rickettsii*.

*Genomic DNA Extraction*

We performed genomic DNA extraction from individual ticks using either Qiagen’s DNeasy Blood and Tissue extraction following manufacturer’s directions or using a phenol-chloroform extraction method for individual ticks as described in (1). In both extraction protocols, Qiagen’s EB elution buffer was used for elution or resuspension. The extraction protocol used for each tick specimen investigated and all results for those specimens are indicated in **Appendix Table 3** as an expansion of **Table 1** found in the main text.

*Mitogenome Sequencing and Analysis*

We amplified whole mitogenomes using our previously described assay (2) with modifications. We used 50uL reactions of repliQa HiFi Toughmix (QuantaBio) with 1-2uL of genomic DNA per sample with the Group A *cox1* and Group A 16s primer sets from (2) in either a MiniAmp (Applied Biosystems, ThermoFisher), SimpliAmp (Applied Biosystems, ThermoFisher), or C1000 Touch (BioRad) thermal cycler. Initially, the Group A *cox1* reactions failed in samples that had successful Group A 16s reactions as determined by gel electrophoresis. We used the partial *cox1* sequences available at the time for *A. kelleyi* (MZ662820.1 and MT780277.1) to design a species-specific *cox1* primer set. The oligos and PCR cycling conditions used for PCR are found in **Appendix** **Table 1**. We purified successful PCR samples using Mag-Bind TotalPure NGS magnetic beads (Omega Bio-tek) following manufacturer’s instructions. The purified amplicons were submitted to either Plasmidsaurus or Quintara for nanopore sequencing with the SQK-RBK114.96 library preparation kit (Oxford Nanopore Technologies) and the R10.4.1 PromethION flow cell (Oxford Nanopore Technologies).

We followed a similar mitogenome assembly pipeline we used previously here (2); however, since no reference mitogenome was readily available on GenBank for *A. kelleyi*, we assembled one using the Illumina data from a metagenomic sequencing dataset generated from *A. kelleyi* larva from New York state (SRR23908069) (3). The Illumina data was first filtered and adapter trimmed using fastp (v0.20.1) (4) with the -q20 parameter used. We used MitoZ (v3.6)(5) to assemble and annotate the mitogenome as previously described (2) but with downsampling of the SRR23908069 data to only 4 gigabases of sequencing data. The mitogenome annotations were manually adjusted in Geneious (v2026.1.1) to avoid overlapping in protein coding gene spans. The mitogenome was reoriented to put the *trnM* gene in the positive-sense and the start of that gene as position 1 for the circular mitogenome. For the PCRs that were successful and sent for sequencing, we took the reads supplied by Plasmidsaurus or Quintara and first used chopper (v0.11.0) (6) to filter out reads less than Q10. We performed assemblies on the filtered reads using flye v2.9.6 (7) with the following parameters: --nano-hq, --meta, -t 8, -i 3, and -g 14.5k. The resulting assemblies typically consisted of four or fewer contigs, with the mitochondrial genome assembled as a single complete contig. The single mitogenome contig was reoriented to start with the *trnM* gene in the plus sense and the start of that gene as position 1 for the sequence based on the *trnM* gene of the SRR23908069 reference. The reoriented mitogenome was polished with medaka (v2.2.0)(8) using the r1041_e82_400bps_sup_v5.2.0 model. Polished mitogenomes were annotated in Geneious Prime (v2026.1.2) (Dotmatics) using the SRR23908069 reference annotations.

We performed phylogenetic analysis of our *A. kelleyi* samples and SRR23908069 mitogenomes in the context of other related *Alectorobius* spp. using the 10AA protein scheme used by Kelava et al. (9). Amino acid sequences for the proteins were aligned for each gene using MAFFT (v7.490) (10) with the G-INS-I option. We used Gblocks (v0.91b) (11) to remove alignment sites with greater than 50% gaps. We performed maximum-likelihood tree estimation using IQ-TREE2 (v2.0.7) (12-15) with an edge-linked partitioned scheme, 10,000 ultrafast bootstrap replicates. The newick tree was visualized using iTOL (v6) (16) and annotated using Inkscape (v1.4.2) (17).

We also performed a phylogenetic analysis using a 581bp fragment of the *cox1* gene for *A. kelleyi* samples that included publicly available sequences on GenBank. We aligned the sequences using MAFFT (v7.490) (10) with the --auto, --thread 12, --adjustdirection settings. We inferred the maximum-likelihood tree using IQ-TREE2 (v2.0.7) (12-15) with -T AUTO and -B 1,000 settings for 1,000 ultrafast bootstrap replicates. The newick tree was visualized using iTOL (v6) (16) and annotated using Inkscape (v1.4.2) (17).

*Pathogen Testing and Species Identification*

We tested for the presence of *Rickettsia* spp. using the panR8 assay (18) and for *Borrelia* spp. using the pan*Borrelia* assay (19). Using PerfeCTa qPCR toughmix mastermix (QuantaBio) with a CFX384 thermal cycler (BioRad), we performed the panR8 assay using 1uM of each primer and 40nM of probe and for the pan*Borrelia* assay we used 600nM of each primer and 200nM of each probe. Oligo sequences and cycling conditions can be found in **Appendix Table1**. Samples were run in technical triplicates with no template controls. We performed the real-time PCR assay a second time for all positive samples, characterized by an average Ct <36.9 for panR8 and average Ct <38.8 for pan*Borrelia*, for confirmation.

End-point PCRs were carried out using the oligos and cycling conditions outlined in **Appendix** **Table 1**. We used 1uL of genomic DNA for each PCR and in the case of the IGS nested PCR, we used 1uL of PCR of the first reaction as template for the second reaction. Successful PCRs were determined by gel electrophoresis, and these reactions were purified using Omega Bio-tek's Mag-Bind TotalPure NGS magnetic beads following manufacturer’s instructions. The IGS amplicons were sent to Plasmidsaurus for nanopore sequencing with the SQK-RBK114.96 library preparation kit and the R10.4.1 PromethION flow cell. The *flaB*, *glpQ*, and *ompA* amplicons were sequenced in-house with an Mk1B sequencer, the SQK-RBK114.96 library preparation kit and the R10.4.1 MinION flow cell following manufacturer’s instructions for amplicon material. The IGS amplicons were provided to us already assembled by Plasmidsaurus. The *flaB*, *gplQ*, and *ompA* amplicons were assembled using the wf-amplicon nextflow pipeline (v1.0.3)( https://github.com/epi2me-labs/wf-amplicon) using the ‘de-novo consensus mode’. For each gene target, sequences from other representative taxa were acquired from GenBank and aligned using MAFFT (v7.490) (10) with the --auto --thread 12 --adjustdirection parameters. Maximum likelihood trees were inferred for each gene target using IQ-TREE2 (v2.0.7) (13-15) with the -T AUTO -B 1000 parameters. Trees were visualized in iTOL (v6) (16) and annotated in InkScape (v1.4.2) (17).

*Metagenomic Sequencing and Analysis*

We performed metagenomic sequencing on both the NE_male01 and NE_female01 samples; however, because the NE_male01 sample was limited, we performed whole genome amplification using Qiagen’s REPLI-g UltraFast Mini kit with 25ng of genomic DNA. A negative control for the REPLI-g reaction was included using nuclease free water in place of genomic DNA sample. These three samples were sequenced at SeqCenter (Pittsburgh, PA, USA) using the Illumina DNA prep kit with the NovaSeq X-plus instrument with 2x151bp reads. The negative control failed to generate any reads as expected.

A bash script (dna_metagenomics_kraken2uniq.sh, see <https://github.com/kneubehl/akelleyi_surveillance>) was used to process and analyze the sequencing data. We deduplicated the Illumina data using BBTool’s Clumpify (v39.01) with exact match deduplication. To remove adapters and reads with a Q-score <20, we used fastp (0.23.4)(4). We performed taxonomic classification of the reads using Kraken2 (k2 wrapper, v2.1.6) with the min_hit_groups=3, kraken_confidence=0.2, and --report-minimizer-data options using NCBI’s core_nt database (6/9/2025 index). The Kraken2 report was appended with reads-per-million included at each level, which was calculated by taking the clade_frags / total reads multiplied by one million. ‘Total reads’ was the number of reads left after deduplication, adapter trimming, and quality-score filtering.

Because NE_male01 had the most “*Borrelia*” fragments, we used that sample to try to assemble the *Borrelia* genome using a read-recruitment and assembly strategy. We used a bash script (bait_assemble.sh, see <https://github.com/kneubehl/akelleyi_surveillance>) to perform the read mapping and assembly. A composite reference was constructed from 19 *Borrelia* genome assemblies (**Appendix Table 2**). We aligned the deduplicated and quality filtered Illumina reads against the composite reference using minimap2 (v2.28-r1209) with the -ax sr and -I 4G parameters (20). We filtered alignments with samtools (21) to retain properly paired records in which at least one mate mapped (-G 12) while excluding secondary and supplementary alignments (-F 0x900). We extracted the read pairs recruited to the reference collection directly from the alignment file using samtools collate (to group mates by read name) piped into samtools fastq, which also restored reverse-strand reads to their original sequencing orientation. We *de novo* assembled the isolated reads with SPAdes (v4.2.0)(22) using default parameters and resulting scaffolds were length-filtered for a minimum length of 500bp with SeqKit (v2.1.0)(23). The length-filtered contig set was compared against the 19 *Borrelia* genome assemblies using BLASTn. Contigs that had less than 90% coverage and <75% sequence identity to any of the sequences in the *Borrelia* reference were removed. We also performed BLASTn(24) to identify and remove redundant contigs (>90% coverage with >95% sequence identity). This final contig set was annotated using NCBI’s PGAP (v2026-06-.18build8602)(25). We aligned the final genome assembly to the *B. puertoricensis* SUM assembly (GCF_023035875.1) using minimap2 with the –ax asm5 setting. The alignment was sorted with samtools, and per-replicon coverage statistics (read counts, breadth, and mean depth) were calculated with samtools coverage.

Phylogenomic analysis and relapsing fever *Borrelia* plasmid family identification was performed with the annotated *B. puertoricensis* assembly from *A. kelleyi* (*B. puertoricensis* OMA). We used Panaroov (v1.7.0)(26) to identify single-copy, core genes across nine different relapsing fever *Borrelia* spp. and 14 different genome assemblies (list of GenBank accessions found in **Appendix Table 2**) as described previously (27). The maximum likelihood tree was inferred using IQ-TREE2 with an edge-linked partitioning scheme and 1,000 ultrafast bootstrap replicates. The tree was visualized in iTOL (v6) and annotated in InkScape. We identified relapsing fever *Borrelia* plasmid families in the *B. puertoricensis* OMA genome using InterProScan (v5.65-101.0)(28) and the CDD database to identify the PF32 genes (cd02038 and cd02042). We compared PF32 genes against previously typed PF32 sequences from (27) using BLASTn and classified *B. puertoricensis* OMA genes based on >95% query coverage and approximately 90% sequence identity to the corresponding reference PF32 types.

*Bloodmeal Analysis*

We performed 12S PCR analysis using the 6F/9R primers sets developed in (29). We used 1uL of DNA from either the purified NE_male01 whole genome amplification, genomic DNA isolation of NE_female01 and used 1uL of the whole genome amplification negative control and 1uL of nuclease free water used to prepare the 12S PCR mastermix. We prepared 50uL PCRs with 2x Q5 mastermix and used the following cycling conditions: 98C, 30s, 1x | 98C, 5s; 54C, 10s; 72C, 5s, 40x | 72C, 2min; 10C hold on a SimpliAmp thermal cycler (Applied Biosystems). Five microliters of the PCR reactions were visualized on a 1.5% agarose/Tris-Acetate-EDTA gel with 1x GelRed to confirm presence of a ~150bp band. All PCRs were digested with 1uL of 20mg/mL of proteinase K for one minute at room temperature and then purified with 1.8x Omega Bio-tek’s Mag-Bind TotalPure NGS beads following manufacturer’s instructions. Purified amplicons were quantified using a Qubit 4 with the 1x dsDNA Broad Range assay.

Amplicons were sequenced using Oxford Nanopore Technologies. We used the SQK-NBD114-24 native barcoding kit with the R10.4.1 flow cell and the Mk1D sequencer. We prepared 250fmol of each sample or the max volume (12.5uL) for the PCR negative control since no DNA was detectable by Qubit. We followed the manufacturer’s protocol for library preparation but using 1.8x of the AMPure beads for each reaction clean up step. The entire library was loaded onto the flow cell at the end of the protocol. The sequencing data were basecalled and demultiplexed using dorado v2.1.2 with the –no-trim and –barcode-both-ends options and with the sup v5.2.0 basecalling model.

We analyzed the basecalled and demultiplexed data using an amplicon sequence variant generation pipeline following savont (v0.7.0)’s (30) recommendations (see savont_12S_pipeline.sh bash script at <https://github.com/kneubehl/akelleyi_surveillance>). We used porechop (v0.2.4) (31) to remove sequencing adapters and cutadapt (v5.2) (32) to select for only reads that have both the forward (6F) and reverse (9R) primers present. Savont was used with the following parameters: --min-read-length 100 --max-read-length 150 --low-polymorphism. The ASVs from this pipeline were taxonomically classified using BLASTn with the core_nt database.

**Personal Communication with Bobbi Pritt, MD**

Below is a quote from Dr. Bobbi Pritt, MD, MSc. from email correspondence that occurred between her and Dr. Alexander Kneubehl, PhD on 12/1/2026. Dr. Pritt was involved in the locally acquired case of *Borrelia puertoricensis* infection in a patient from Wisconsin. The MN22-0132 isolate was isolated from this patient. She has provided the statement and certification of the statement below:

"Based on the patient’s reported travel and exposure history, the infection was determined to have been locally acquired in Wisconsin.

I certify that the exposure history I provided for the Wisconsin patient associated with Borrelia sp. MN22-0132 is accurate, and I authorize its use in the manuscript.”

Bobbi S. Pritt, MD, MSc

Professor, Laboratory Medicine and Pathology

Chair, Division of Clinical Microbiology

Director, Clinical Parasitology Laboratory

Mayo Clinic

Rochester, MN

**Appendix Tables**

| **Appendix Table 1. Oligos and PCR Cycling Conditions** | | | | |
| --- | --- | --- | --- | --- |
| **Oligo** | **Oligo Sequence (5'-3')** | **Purpose and Mastermix** | **PCR Cycling Conditions** | **Reference** |
| akelleyi_ssP1F | GAACAGGTTGAACTGTTTATCC | whole mitogenome amplification of *A. kelleyi* ticks, repliQa HiFi toughmix | 95C, 1min, 1x \| 95C 10s, 58C 15s, 68C 2.5min, 35x \|68C, 1min, 1x \| 12C hold | This study |
| akelleyi_ssP1R | CGACTCCTCTTTCAGTTAAGG |  |  |  |
| Group A cox1F | CATATAGATAAAATAGWTTGCGACC | whole mitogenome amplification of *A. kelleyi* ticks, repliQa HiFi toughmix | 95C, 1min, 1x \| 95C 10s, 58C 15s, 68C 2.5min, 35x \|68C, 1min, 1x \| 12C hold | (2) |
| Group A cox1R | AACTATCCAAAATWATWACGCTGTTATCC |  |  |  |
| PanR8_F | AGCTTGCTTTTGGATCATTTGG | detection of *Rickettsia* spp., PerfeCTa qPCR toughmix | 95C, 3min, 1x \| 95C 10s, 60C 45s, 45x | (18) |
| PanR8_R | TTCCTTGCCTTTTCATACATCTAGT |  |  |  |
| PanR8_P | FAM-CCTGCTTCT-ZEN-ATTTGTCTTGCAGTAACACGCCA-IABkFQ |  |  |  |
| pan*Borrelia*_F | AGCYTTTAAAGCTTCGCTTGTAG | detection of *Borrelia* spp., PerfeCTa qPCR toughmix | 95C, 3min, 1x \| 95C 10s, 60C 45s, 45x | (19) |
| pan*Borrelia*_R | GCCTCCCGTAGGAGTCTG G |  |  |  |
| pan*Borrelia*_P | FAM-CCGGCCTGA-ZEN-GAGGGTGAWCGG-IABkFQ |  |  |  |
| RR190-70 | ATGGCGAATATTTCTCCAAAA | end-point partial *Rickettsia* *ompA* gene amplification for sequencing, repliQa HiFi toughmix | 98C, 30s, 1x \| 98C 10s, 59C 5s, 68C 1s, 35x \| 12C hold | (33) |
| RR190-701 | GTTCCGTTAATGGCAGCATCT |  |  |  |
| glpQ F+1 | GGGGTTCTGTTACTGCTAGTGCCATTAC | end-point *Borrelia* *glpQ* gene amplification for sequencing, repliQa HiFi toughmix | 98C, 30s, 1x \| 98C 10s, 65C 5s, 68C 2s, 35x \| 12C hold | Modified from (34) |
| Rev-2_v2 | CAATACTAAGACCAGTTGCTCCTCC |  |  |  |
| Fla-ans5′_v2 | ATATCCTTTTAAAGAGACAAATGG | end-point *Borrelia* *flaB* gene amplification for sequencing, repliQa HiFi toughmix | 98C, 30s, 1x \| 98C 10s, 56C 5s, 68C 1s, 35x \| 12C hold | Modified from (34) |
| Btur-fla3′_v2 | GGTTCCTGACTTTAACAC |  |  |  |
| rrs–rrlA IGS_F | GTATGTTTAGTGAGGGGGGTG | end-point *Borrelia* *IGS* gene amplification reaction 1, repliQa HiFi toughmix | 98C, 30s, 1x \| 98C 10s, 63C 5s, 68C 1s, 35x \| 12C hold | (35) |
| rrs–rrlA IGS_R | GGATCATAGCTCAGGTGGTTAG |  |  |  |
| rrs–rrlA IGS_Fn | AGGGGGGTGAAGTCGTAACAAG | end-point *Borrelia* *IGS* gene amplification reaction 2 (nested) for sequencing, repliQa HiFi toughmix | 98C, 30s, 1x \| 98C 10s, 64C 5s, 68C 1s, 35x \| 12C hold | (35) |
| rrs–rrlA IGS_Rn | GTCTGATAAACCTGAGGTCGGA |  |  |  |

|  | **Appendix Table 2. Borrelia Genomes Used for Read Recruitment** | |
| --- | --- | --- |
| **Isolate** | | **RefSeq Accession** |
| *Borrelia burgdorferi* B31 | | GCF_000008685.2 |
| *Borrelia duttonii* Ly | | GCF_000019685.1 |
| *Candidatus* Borrelia tachyglossi Bc-F10-1268 | | GCF_003076595.1 |
| *Borrelia miyamotoi* LB-2001 | | GCF_017748085.1 |
| *Borrelia coriaceae* Co53 | | GCF_023035295.1 |
| *Borrelia turicatae* BTE5EL | | GCF_023035415.1 |
| *Borrelia anserina* BA2 | | GCF_023035575.1 |
| *Borrelia hermsii* DAH | | GCF_023035675.1 |
| *Borrelia nietonii* YOR | | GCF_023035795.1 |
| *Borrelia parkeri* SLO | | GCF_023035815.1 |
| *Borrelia venezuelensis* RMA01 | | GCF_023035835.1 |
| *Borrelia turicatae* 91E135 | | GCF_023035855.1 |
| *Borrelia puertoricensis* SUM | | GCF_023035875.1 |
| *Candidatus* Borrelia fainii Qtaro | | GCF_027925085.1 |
| *Borrelia turicatae* BTCAM1 | | GCF_036362965.1 |
| *Borrelia recurrentis* PAbJ | | GCF_042466555.1 |
| *Borrelia* sp. MN22-0132 | | GCF_049201035.1 |
| *Borrelia puertoricensis* CAU1 | | GCF_051132515.1 |
| *Borrelia turicatae* ZLK | | GCF_057772465.1 |

| **Appendix Table 3. Summary of Results from Ticks Submitted to BCM** | | | | | | |
| --- | --- | --- | --- | --- | --- | --- |
| **Sample** | **Life Stage** | **Collection Date** | **Location** | **Mitogenome** | **panR8 (*Rickettsia* spp.)** | **panBorrelia** |
| PA_nymph01 | nymph | 18-Nov-2022 | USA:PA, Bucks County | complete (14,417bp) | neg | neg |
| WI_male01 | male | 18-Nov-2022 | USA:WI, Cumberland | incomplete (14,407bp)* | neg | neg |
| WI_female01‡ | female | 18-Nov-2022 | USA:WI, Cumberland | not performed | not performed | not performed |
| WI_nymph01 | nymph | Jul-2022 | USA:WI, Cumberland | not enough DNA | not enough DNA | not enough DNA |
| WI_Tomah01 | female | 26-Sept-2025 | USA:WI, Tomah | not amplified | pos | neg |
| WI_Tomah02 | male | 26-Sept-2025 | USA:WI, Tomah | not amplified | pos | neg |
| WI_TomahST | nymph | 26-Sept-2025 | USA:WI, Tomah | not amplified | pos | neg |
| WI_Pardeeville01 | female | 3-Apr-2026 | USA:WI, Pardeeville | complete (14,421bp) | pos | neg |
| WI_Kewaunee01 | female | 10-Sept-2025 | USA:WI, Kewaunee | complete (14,422bp) | pos | neg |
| NE_nymph01 | nymph | Dec-2021 | USA:NE, Omaha | not amplified | pos | neg |
| NE_nymph02 | nymph | Dec-2021 | USA:NE, Omaha | not amplified | pos | neg |
| NE_nymph03 | nymph | Dec-2021 | USA:NE, Omaha | not amplified | pos | neg |
| NE_nymph04 | nymph | Dec-2021 | USA:NE, Omaha | not enough DNA | not enough DNA | not enough DNA |
| NE_nymph05 | nymph | Dec-2021 | USA:NE, Omaha | not enough DNA | not enough DNA | not enough DNA |
| NE_female01 | female | 25-June-2022 | USA:NE, Omaha | complete (14,426bp) | pos | pos |
| NE_female02 | female | Dec-2021 | USA:NE, Omaha | not amplified | pos | neg |
| NE_male01 | male | Feb-2022 | USA:NE, Omaha | complete (14,427bp) | pos | pos |
| *WI_male02 only amplified with one primer set for mitogenome sequencing and is likely missing ~10-15bp of the 16s rRNA gene. | | | | | | |
| ‡This tick was sent to BCM alive and has been stored in our insectary and not fed for over three years. As of 2026-Sept-29, the tick is still alive and active. | | | | | | |

**Appendix Figures**

**Appendix Figure 1**

**A**

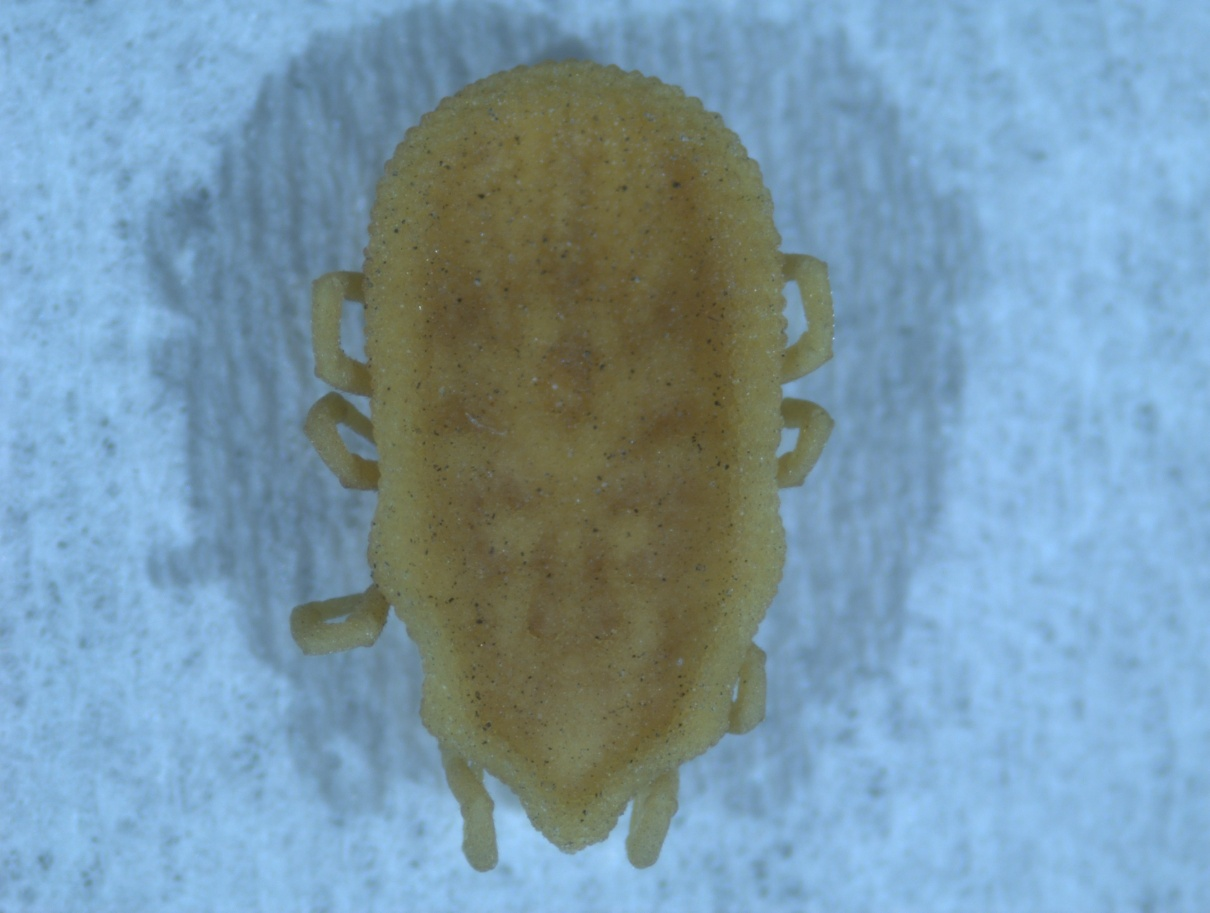

**B**

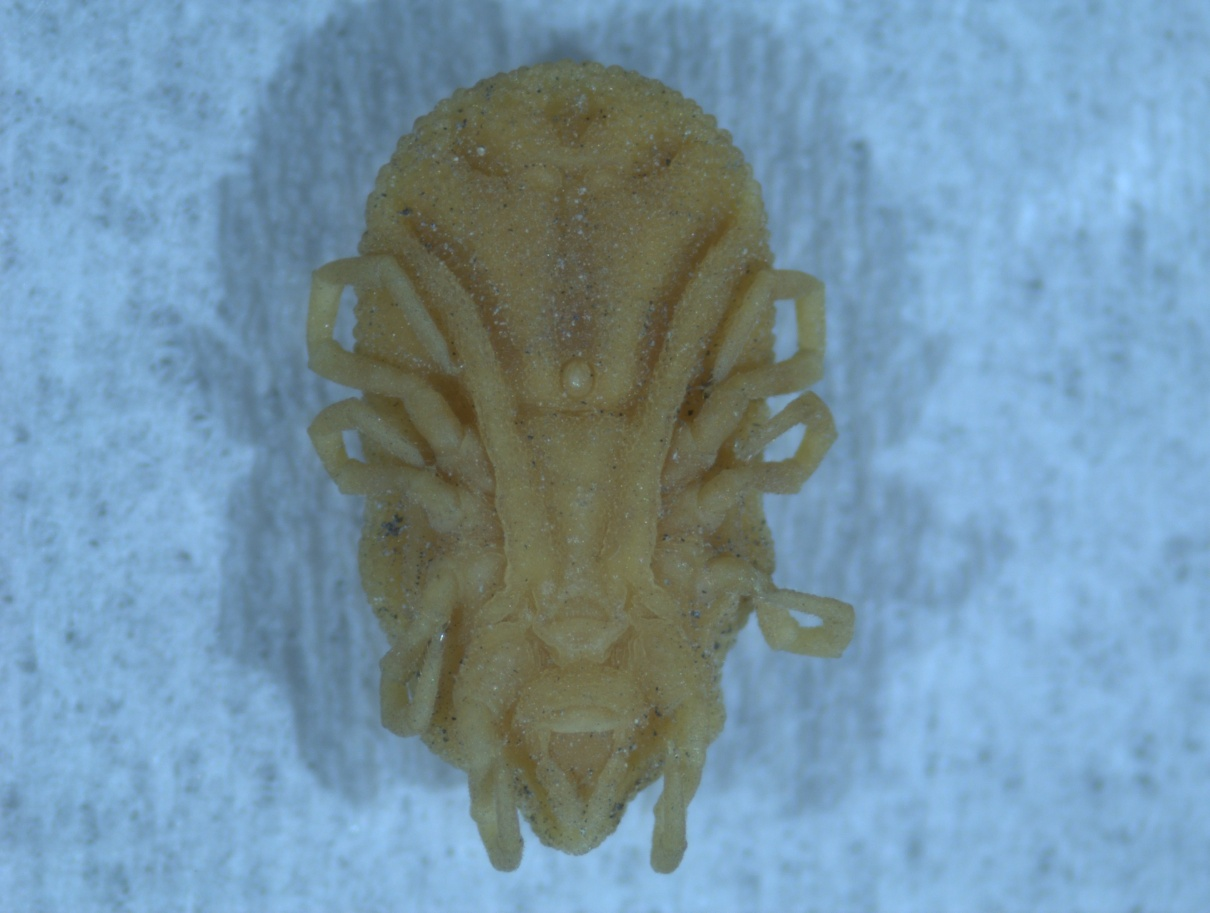

**Appendix Figure 1. Original *A. kelleyi* images from Figure 1 of the main text.**

**Appendix Figure 2.**

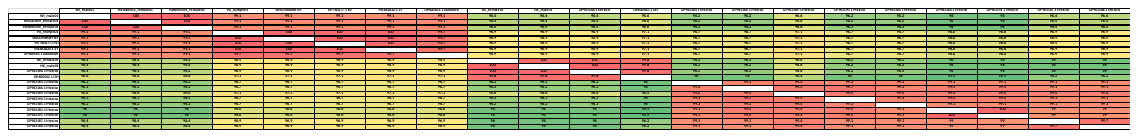

**Appendix Figure 2. Pair-wise alignment of partial *cox1* sequence highlights genetic diversity in *A. kelleyi* ticks.** A 581bp fragment of the *cox1* gene was aligned with MAFFT and the percent sequence identity between each alignment are reported in this heatmap. The GenBank identifiers and state of location indicated in the sample name (NE, Nebraska, NJ; New Jersey, NY; New York, OH; Ohio, PA; Pennsylvania, VT; Vermont, WI; Wisconsin). The percentages scale from red (more identical) to green (less identical).

**Appendix References**

1.	Armstrong BA, Brandt KS, Goodrich I, Gilmore RD. Evaluation of immunocompetent mouse models for *Borrelia miyamoto*i infection. Microbiol Spectr. 2023;11(2):e04301–22.

2.	Kneubehl AR, Muñoz-Leal S, Filatov S, de Klerk DG, Pienaar R, Lohmeyer KH, et al. Amplification and sequencing of entire tick mitochondrial genomes for a phylogenomic analysis. Sci Rep. 2022;12(1):1–13.

3.	Occi JL, Price DC, Hall M, Campbell V, Stronsick S, Sullivan CF, et al. *Rickettsia* and relapsing fever *Borrelia* in *Alectorobius kelleyi* (Ixodida: Argasidae) from peri domestic bats in the northeastern United States. Ticks Tick Borne Dis. 2023 May;14(3):102157.

4.	Chen S, Zhou Y, Chen Y, Gu J. fastp: an ultra-fast all-in-one FASTQ preprocessor. Bioinformatics. 2018 Sep 1;34(17):i884–i90.

5.	Meng G, Li Y, Yang C, Liu S. MitoZ: a toolkit for animal mitochondrial genome assembly, annotation and visualization. Nucleic Acids Res. 2019 Jun 20;47(11):e63.

6.	De Coster W, Rademakers R. NanoPack2: population-scale evaluation of long-read sequencing data. Bioinformatics. 2023;39(5):btad311.

7.	Kolmogorov M, Bickhart DM, Behsaz B, Gurevich A, Rayko M, Shin SB, et al. metaFlye: scalable long-read metagenome assembly using repeat graphs. Nat Methods. 2020;17(11):1103–10.

8.	medaka: Sequence correction provided by ONT Research. [cited 2020 April 1]; Available from: <https://github.com/nanoporetech/medaka>

9.	Kelava S, Mans BJ, Shao R, Moustafa MAM, Matsuno K, Takano A, et al. Phylogenies from mitochondrial genomes of 120 species of ticks: Insights into the evolution of the families of ticks and of the genus *Amblyomma*. Ticks Tick Borne Dis. 2021 Jan;12(1):101577.

10.	Katoh K, Standley DM. MAFFT multiple sequence alignment software version 7: improvements in performance and usability. Mol Biol Evol. 2013 Apr;30(4):772–80.

11.	Castresana J. Selection of conserved blocks from multiple alignments for their use in phylogenetic analysis. Mol Biol Evol. 2000;17(4):540–52.

12.	Chernomor O, von Haeseler A, Minh BQ. Terrace aware data structure for phylogenomic inference from supermatrices. Syst Biol. 2016 Nov;65(6):997–1008.

13.	Kalyaanamoorthy S, Minh BQ, Wong TKF, von Haeseler A, Jermiin LS. ModelFinder: fast model selection for accurate phylogenetic estimates. Nat Methods. 2017 Jun;14(6):587–9.

14.	Hoang DT, Chernomor O, von Haeseler A, Minh BQ, Vinh LS. UFBoot2: Improving the ultrafast bootstrap approximation. Mol Biol Evol. 2018 Feb 1;35(2):518–22.

15.	Minh BQ, Schmidt HA, Chernomor O, Schrempf D, Woodhams MD, von Haeseler A, et al. IQ-TREE 2: New models and efficient methods for phylogenetic inference in the genomic era. Mol Biol Evol. 2020 May 1;37(5):1530–4.

16.	Letunic I, Bork P. Interactive Tree of Life (iTOL) v6: recent updates to the phylogenetic tree display and annotation tool. Nucleic Acids Res. 2024:gkae268.

17.	Inkscape. 2022 [cited; Available from: <https://inkscape.org>

18.	Kato CY, Chung IH, Robinson LK, Austin AL, Dasch GA, Massung RF. Assessment of real-time PCR assay for detection of *Rickettsia* spp. and *Rickettsia rickettsii* in banked clinical samples. J Clin Microbiol. 2013 Jan;51(1):314–7.

19.	Kingry LC, Anacker M, Pritt B, Bjork J, Respicio-Kingry L, Liu G, et al. Surveillance for and discovery of *Borrelia* species in US patients suspected of tickborne illness. Clin Infect Dis. 2018 Jun 1;66(12):1864–71.

20.	Li H. Minimap2: pairwise alignment for nucleotide sequences. Bioinformatics. 2018 Sep 15;34(18):3094–100.

21.	Li H, Handsaker B, Wysoker A, Fennell T, Ruan J, Homer N, et al. The sequence alignment/map format and SAMtools. Bioinformatics. 2009 Aug 15;25(16):2078–9.

22.	Bankevich A, Nurk S, Antipov D, Gurevich AA, Dvorkin M, Kulikov AS, et al. SPAdes: a new genome assembly algorithm and its applications to single-cell sequencing. J Comput Biol. 2012 May;19(5):455–77.

23.	Shen W, Sipos B, Zhao L. SeqKit2: A Swiss army knife for sequence and alignment processing. Imeta. 2024;3(3):e191.

24.	Camacho C, Coulouris G, Avagyan V, Ma N, Papadopoulos J, Bealer K, et al. BLAST+: architecture and applications. BMC Bioinform. 2009 Dec 15;10:421.

25.	Tatusova T, DiCuccio M, Badretdin A, Chetvernin V, Nawrocki EP, Zaslavsky L, et al. NCBI prokaryotic genome annotation pipeline. Nucleic Acids Res. 2016 Aug 19;44(14):6614–24.

26.	Tonkin-Hill G, MacAlasdair N, Ruis C, Weimann A, Horesh G, Lees JA, et al. Producing polished prokaryotic pangenomes with the Panaroo pipeline. Genome Biol. 2020 Jul 22;21(1):180.

27.	Kneubehl AR, Krishnavajhala A, Leal SM, Replogle AJ, Kingry LC, Bermúdez SE, et al. Comparative genomics of the Western Hemisphere soft tick-borne relapsing fever borreliae highlights extensive plasmid diversity. BMC Genom. 2022;23(1):1–22.

28.	Jones P, Binns D, Chang HY, Fraser M, Li W, McAnulla C, et al. InterProScan 5: genome-scale protein function classification. Bioinformatics. 2014 May 1;30(9):1236–40.

29.	Humair P-F, Douet V, Cadenas FM, Schouls LM, Pol IVD, Gern L. Molecular identification of bloodmeal source in Ixodes ricinus ticks using 12S rDNA as a genetic marker. Journal of Medical Entomology. 2007;44(5):869–80.

30.	Shaw J, Riisgaard-Jensen M, Andersen KS, Kirkegaard R, Dueholm MKD, Li H. Sensitive long-read amplicon sequence variant recovery with savont. bioRxiv. 2026:2026.05. 26.727271.

31.	Wick R. Porechop: adapter trimmer for Oxford Nanopore reads. 2018 [cited 2026; Available from: <https://github.com/rrwick/Porechop>

32.	Martin M. Cutadapt removes adapter sequences from high-throughput sequencing reads. EMBnet journal. 2011;17(1):10–2.

33.	Roux V, Fournier PE, Raoult D. Differentiation of spotted fever group rickettsiae by sequencing and analysis of restriction fragment length polymorphism of PCR-amplified DNA of the gene encoding the protein rOmpA. J Clin Microbiol. 1996 Sep;34(9):2058–65.

34.	Schwan TG, Raffel SJ, Schrumpf ME, Policastro PF, Rawlings JA, Lane RS, et al. Phylogenetic analysis of the spirochetes *Borrelia parkeri* and *Borrelia turicatae* and the potential for tick-borne relapsing fever in Florida. J Clin Microbiol. 2005 Aug;43:3851–9.

35.	Bunikis J, Garpmo U, Tsao J, Berglund J, Fish D, Barbour AG. Sequence typing reveals extensive strain diversity of the Lyme borreliosis agents *Borrelia burgdorferi* in North America and *Borrelia afzelii* in Europe. Microbiology. 2004;150:1741–55.
